# Insights into the genetic diversity and population structure of cultivated and wild cowpea (*Vigna unguiculata*) germplasm: Implications for conservation and utilization

**DOI:** 10.64898/2026.12.11.773266

**Authors:** Meki S. Muktar, Alemayehu Teressa Negawo, Yilikal Assefa, Chris S. Jones

**Affiliations:** Livestock Genetics, Nutrition and Feed Resources, International Livestock Research Institute (ILRI), Ethiopia; Livestock Genetics, Nutrition and Feed Resources, International Livestock Research Institute (ILRI), Kenya

**Keywords:** Forage-cowpea, DArTseq, core collection, wild relatives, ILRI-genebank

## Abstract

Cowpea (*Vigna unguiculata* (L.) Walp.) is an important multipurpose legume with considerable potential for improving forage availability and quality, particularly in arid and semi-arid livestock production systems. Understanding the genetic diversity and population structure of conserved germplasm is essential for its effective conservation and utilization in breeding and genetics programmes. This study characterized the genetic diversity and population structure of approximately 80% of the cowpea accessions maintained in the International Livestock Research Institute (ILRI) forage genebank using genome-wide DArTseq markers, complemented by passport information. Genotyping of 1,663 individual plants representing 555 accessions generated 50,772 single-nucleotide polymorphisms (SNPs) and 33,706 SilicoDArT markers, of which 93% and 83%, respectively, were mapped onto the cowpea reference genome. A final panel of 609 genotypes was established following the identification of genetic relationships among plants maintained under the same accession number. Bayesian population structure analysis, hierarchical clustering, and multidimensional scaling revealed substantial genetic diversity and clear differentiation between cultivated and wild germplasm. The cultivated genotypes were further differentiated into three distinct genetic clusters, with an additional admixed group indicating complex genetic relationships within the collection. The wild taxa, comprising *V. unguiculata* subsp. *dekindtiana*, *V. unguiculata* subsp. *pubescens*, and *V. unguiculata* var. *spontanea*, showed distinct genetic groupings. Geographic distribution patterns indicated some correspondence between genetic groups and regions of origin, although interpretation was constrained by incomplete passport information. Based on the molecular and passport information, representative core collections comprising 20% and 53% of the cultivated accessions were developed, while the wild taxa were considered separately as a complementary genetic resource. These findings provide valuable insights into the genetic composition of the ILRI cowpea collection and establish a foundation for improved germplasm conservation, targeted evaluation and utilization, and genetic and genomic research, ultimately supporting the development of high-yielding, nutritionally superior, and climate-resilient forage cowpea varieties for sustainable livestock production.

## Introduction

Cowpea (*Vigna unguiculata* L. Walp.) is one of the most important legume crops in Sub-Saharan Africa (SSA), serving as a multi-purpose crop that provides food for humans, feed for livestock, and essential ecosystem services (Kim et al., 2025; Tulu et al., 2023; Kebede and Bekeko, 2020). The grain contains 20 to 32% protein, making it one of the highest-quality plant protein sources available to resource-poor households (Zolqadri and Li, 2025). However, the nutritional and economic value of cowpea extends beyond its grain. Leaves and shoots usually contain more than 20% crude protein (Heuzé et al., 2015). In addition, the haulms, which are often overlooked in research and development, contain 10 to 17% crude protein and serve as a vital dry-season feed for livestock across SSA countries (Singh et al., 2003; Tarawali et al., 2002). The crop is particularly valued for its adaptability to marginal environments, including drought-prone and low-fertility soils, making it an important crop for food and nutritional security in arid and semi-arid regions. Owing to its nitrogen-fixing capabilities, exceptional heat tolerance and low input requirements (Shanko and Andargie, 2025), cowpea remains a central crop for climate-resilient agriculture and sustainable cropping systems globally.

West Africa is widely recognised as the primary centre of origin and domestication of cowpea, although substantial genetic diversity and diversification are also evident in East Africa (Herniter et al., 2020; Xiong et al., 2018; Huynh et al., 2013). Recent genomic studies have suggested the possibility of two independent domestication events, one in West Africa and another in East Africa (Dramé et al., 2026; Fiscus et al., 2024; Panzeri et al., 2022), highlighting the complex domestication history of the species. Through historical trade and migration routes, cowpea has spread extensively across Southern Africa, the Indian subcontinent, and parts of Southeast Asia, establishing secondary centers of genetic diversity (Herniter et al., 2020; Huynh et al., 2013). Today, cowpea is cultivated on approximately 14 million hectares globally, with Africa accounting for over 95% of global production (FAO, 2022). Within Africa, West Africa dominates cowpea production, with Nigeria and Niger among the leading producers and accounting for a substantial share of global output (Kim et al., 2025). East Africa is another important cowpea-growing region, contributing to the crop’s cultivation, genetic diversity and utilisation in food and livestock feed systems (Kouam et al., 2026; Kim et al., 2025; Owade et al., 2019). In Eastern Africa, production is heavily concentrated in Tanzania, Kenya, Uganda and parts of Ethiopia and South Sudan (Kebede and Bekeko, 2020). In Southern Africa, top producers include Mozambique, Malawi, Zambia, and Zimbabwe, along with regional production in northern South Africa (Kim et al., 2025). Outside Africa, cowpea cultivation spans key warm-temperate, tropical and subtropical regions worldwide: In East and Southeast Asia, specialized cultivar groups such as the yardlong bean (*V. unguiculata* group Sesquipedalis) are widely grown as fresh vegetable crops (Zhang et al., 2024; Ofem et al., 2025). Brazil is the leading cowpea producer in the Western Hemisphere, particularly in its North and Northeast regions, where cowpea (locally known as feijão-caupi) is grown by both smallholders and mechanised farms (Franco et al., 2025). Cowpea is grown in the southern United States mainly for soil management and livestock feed (Osipitan et al., 2021), while Southern European production serves regional food markets and forage needs (Lazaridi and Bebeli, 2023). In Australia, cowpea is cultivated as a summer forage legume for livestock feeding, particularly for fattening sheep and cattle, and is also considered a valuable feed for dairy cows (Mullen, 2026).

Despite its potential grain yield of 1 to 4 t/ha and forage dry matter yield of 3 to 10 t/ha (Cook et al., 2020), cowpea productivity on smallholder farms, particularly in SSA, remains low. Average grain and forage dry matter yields are reported to be around 0.5 t/ha, reflecting substantial yield gaps associated with lack of improved varieties, biotic and abiotic stresses, and socioeconomic constraints that limit crop production (Kim et al., 2025; Kebede and Bekeko, 2020; Heuzé et al., 2015). Biotic factors pose the primary challenge, with devastating insect pests like cowpea aphids (*Aphis craccivora*), flower thrips (*Megalurothrips sjostedti*), legume pod borers (*Maruca vitrata*), and other pod-sucking bugs damaging plants from the field to harvest, while post-harvest losses from the cowpea weevil (*Callosobruchus maculatus*) compromise stored grain quality (Kim et al., 2025; Kodandaraa et al., 2025; Omomowo and Babalola, 2021). Yields are further suppressed by parasitic weeds (*Striga gesnerioides* and *Alectra vogelii*), viral infections such as Cowpea Aphid-Borne Mosaic Virus (CABMV), and destructive fungal and bacterial diseases like anthracnose and bacterial blight (Omoigui et al., 2018). These biotic pressures are amplified by abiotic stresses including terminal drought, high temperatures during anthesis causing flower abortion, severe soil phosphorus deficiency, soil acidity or salinity, which limit root establishment and biological nitrogen fixation (Kim et al., 2025; Veeranagappa et al., 2022; Omomowo and Babalola, 2021).

Cowpea research remains underfunded relative to the crop’s importance, reflecting historically limited investment in breeding and genomic resource development. Consequently, cowpea has often been classified as an ‘orphan crop’ (Pearson et al., 2026). Nevertheless, recent advances in breeding (Kim et al., 2025) and genomic resource development (Fiscus et al., 2024; Ongom et al., 2024; Liang et al., 2022; Lonardi et al., 2019; Boukar et al., 2016) have created new opportunities for genetic improvement. The availability of a cowpea reference genome (Lonardi et al., 2019) has facilitated genomic research, including genome-wide association studies (GWAS), enabling researchers to dissect the genetic architecture of key traits related to domestication (Lo et al., 2017), flowering time (Paudel et al., 2021; Muñoz-Amatriaín et al., 2021), agronomic traits (Mohammed et al., 2025; Muñoz-Amatriaín et al., 2021), photoperiod sensitivity (Sansa et al., 204), and resistance to biotic stresses, including *Striga gesnerioides*, aphid, legume pod borer, and various viral and fungal pathogens (Kityo et al., 2024; Koura et al., 2024:, Agbim, 2023; Thio et al., 2021). As genomic resources continue to expand, well-characterised genebank collections remain essential for accessing and utilising the genetic diversity needed to advance cowpea improvement. The CGIAR centers maintain extensive cowpea genetic resources. The International Institute of Tropical Agriculture (IITA) holds more than 16,000 accessions (IITA 2026), while the International Livestock Research Institute (ILRI) forage genebank conserves over 697 diverse cowpea accessions (https://www.genesys-pgr.org/). Together, these collections form part of the CGIAR’s global cowpea collection, which comprises more than 17,000 accessions and represents the world’s largest collections of cowpea genetic resources. Other major collections are maintained by the United States Department of Agriculture (USDA) National Plant Germplasm System in the United States and the National Bureau of Plant Genetic Resources (NBPGR) in India (Pearson et al., 2026; Kim et al., 2025). Unlocking the potential of these cowpea genetic resources is essential for accelerating crop improvement and offers an important opportunity to strengthen food and feed security, improve livestock productivity, and enhance resilience to climate change, particularly in dryland farming systems.

Here, we explore the genetic diversity conserved in the cowpea collection held in the ILRI forage genebank to understand patterns of genetic diversity and population structure, and to enhance their effective utilization and accelerate the development of improved forage varieties for climate-resilient livestock production systems. We analysed 555 cowpea accessions, comprising cultivated and wild subspecies collected from 36 countries across Africa, Asia, North America, Latin America and the Caribbean, and Oceania. High-density genome-wide DArTseq markers were used to characterize the genetic diversity and population structure of the collection. The findings provide valuable insights into the genetic diversity and relationships within this germplasm, supporting its effective conservation and utilization in research and improvement programs.

## Results

### Cowpea genetic resources maintained in the ILRI Forage Genebank

The ILRI forage genebank conserves a diverse collection of 697 cowpea (*Vigna unguiculata*) accessions, forming part of the CGIAR’s global cowpea collection of over 17,000 accessions, which represents the largest ex situ cowpea germplasm resource worldwide (Fatokun et al., 2018). This collection captures a broad spectrum of the crop’s genetic diversity and geographic distribution, providing an invaluable resource for conservation, research, and crop improvement.

The accessions originate from 36 countries spanning Africa, Asia, the Americas, and Oceania (Figure 1), reflecting the crop’s extensive adaptation to diverse agroecological conditions. Most of the accessions were sourced from West Africa (41%), the primary center of origin, domestication and diversification of cowpea (Dramé et al., 2026; Fiscus et al., 2024). Significant representation is also found from Southern Africa (18%) and East Africa (13%), regions where cowpea is widely cultivated, diversified, and adapted to a range of production environments (Herniter et al., 2020; Xiong et al., 2018; Huynh et al., 2013).

**Figure 1.**
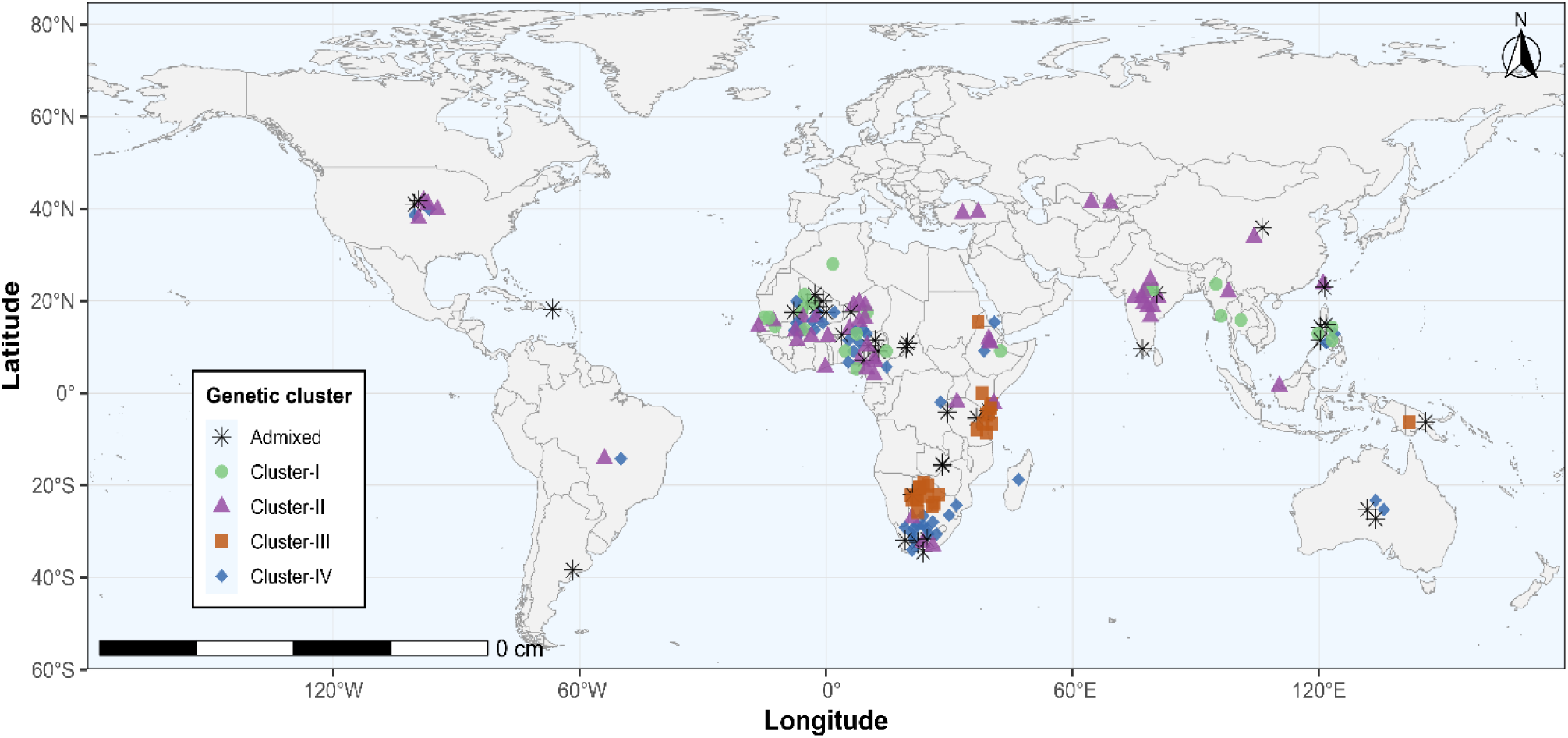
Geographic distribution of cowpea genotypes included in the study, showing their recorded geographical origins. Each point represents an accession, with colours and symbols indicating its assigned genetic cluster based on Bayesian admixture analysis in STRUCTURE (K = 4).

Outside Africa, Asia contributes 17% of the collection, with a substantial proportion originating from India, a region where cowpea has been cultivated for centuries and has undergone considerable adaptation and diversification (Boukar et al., 2019). Additional accessions were collected from North America (5%), Latin America and the Caribbean (3%), and Oceania (3%), demonstrating the crop’s successful dissemination beyond its center of origin and its importance in agricultural systems across tropical and subtropical regions worldwide.

The collection comprises both cultivated and wild subspecies of cowpea. The cultivated subspecies, *V. unguiculata* subsp. *unguiculata*, constitutes the vast majority of the accessions (93%) and represents the principal component of the collection. The wild subspecies are composed of *V. unguiculata* subsp. *dekindtiana*, *V. unguiculata* subsp. *pubescens*, and *V. unguiculata* subsp. *unguiculata* var. *spontanea*. Collectively, these wild subspecies account for approximately 7% of the collection. Detailed information on the germplasm collection and associated passport data is provided in Supplementary File S1.

### Generation of high-density genome-wide markers

The DArTseq genotyping generated 50,772 genome-wide single nucleotide polymorphism (SNP) markers and 33,706 SilicoDArT markers providing extensive genome-wide coverage for subsequent analyses (Figure 2). Approximately 93% of the SNP markers and 83% of the SilicoDArT markers were able to be mapped onto the eleven chromosomes of the *V. unguiculata* v1.0 reference genome (Lonardi et al., 2019). The highest number of markers mapped onto chromosome 3 followed by chromosomes 7, 5, and 9, while the lowest number of markers mapped onto chromosome 2 (Figure 1). The missing values ranged from 0 to 80 % with an average of 17% for SNP markers, while for SilicoDArT markers it ranged from 0 to 19% with an average of 5%. The polymorphic information content (PIC) and heterozygosity (He) values ranged from 0 to 0.38 and 0 to 0.50, with an average value of 0.08, for SNP and SilicoDArT markers, respectively.

**Figure 2.**
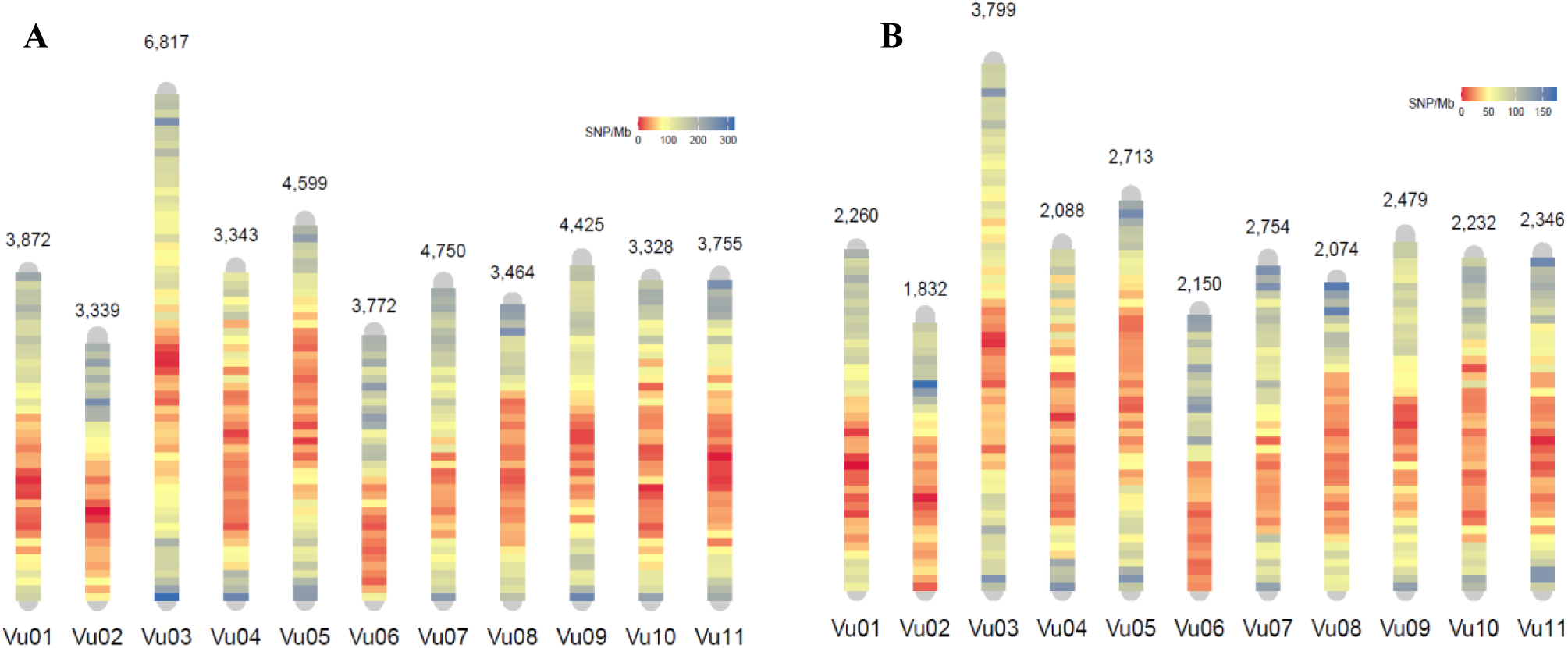
Heatmaps illustrating the high-density genome-wide DArTseq markers generated across approximately 80% of the ILRI cowpea collection. A total of 50,772 SNP markers (A) and 33,706 SilicoDArT markers (B) were generated and approximately 93% of the SNPs and 83% of the SilicoDArTs were mapped across the 11 chromosomes of the *V. unguiculata* v1.0 reference genome (Lonardi et al., 2019). Chromosome sizes are based on the reference genome sequence. Marker density was calculated within 1 Mb windows and is displayed by a colour gradient from blue (low density), yellow (medium density), to red (high density).

To assess within-accession genetic variation and genetic uniformity, multiple plants were sampled from individual accessions. Consequently, a total of 1,663 plant samples representing 555 accessions, corresponding to approximately 80% of the collection, were included in the analysis. The number of missing values for the samples ranged from 4% to 90%, and 29 samples originating from 23 accessions exhibited more than 50% missing genotype data and were therefore excluded from further analyses. Among these, only two accessions (25170 and 531) were not represented by any remaining samples. The complete failure of these accessions to generate reliable marker data in multiple samples suggests that they may belong to species different from *Vigna unguiculata* despite having seed characteristics similar to the species. Field observations supported this interpretation for accession 531 (Supplemental Figure S1), which displayed distinct morphological characteristics inconsistent with cowpea, confirming its likely misclassification within the collection. For the remaining 21 accessions with samples showing high missing data, at least one representative plant generated acceptable marker data. After filtering for the high missing values, a total of 1,134 samples representing 553 accessions were retained for downstream analyses.

A subset of high-quality polymorphic markers was selected for downstream analyses by applying stringent filtering criteria, including a maximum of 10% missing values, a minor allele frequency (MAF) greater than 1%, a call rate of at least 90%, and pairwise linkage disequilibrium (LD) not exceeding 0.2. These filters were implemented to retain informative markers, reduce redundancy among loci, and minimize the effects of multicollinearity in subsequent analyses. A relatively low MAF threshold (1%) was adopted to preserve rare alleles present in the smallest wild subspecies groups. The retained SNP markers demonstrated good levels of genetic informativeness, with a mean PIC value greater than 0.21 and call rates exceeding 96%, indicating high marker quality and reliable genotyping performance (Supplemental Figure S2).

### Genetic integrity of plants within accessions

Prior to genetic diversity analysis, the genetic integrity and within-accession uniformity of the collection were assessed by genotyping two to four individual plants from each accession. Of the 553 accessions included in the study, marker data for two to four plants were obtained from 467 accessions, representing a total of 1,548 individual plant samples. Pairwise IBD analysis generated 1,878 within-accession comparisons. Among these, 1,268 comparisons (68%) were classified as genetically identical (same individual), indicating a high level of genetic uniformity within the corresponding accessions. In contrast, 406 comparisons (22%) involved plants that exhibited varying degrees of relatedness, including relationships consistent with full siblings, half siblings, parent-offspring, or other closely related categories. The remaining 204 comparisons (11%) were classified as unrelated, indicating the presence of genetically distinct individuals under the same accession (Supplemental File S2; Supplemental Figure S3).

Based on the within-accession IBD analysis, a representative set of plants was selected for downstream genetic diversity analyses to minimize redundancy while preserving genetically distinct accessions. For accessions in which all sampled plants were genetically identical (classified as the same individual), one representative plant with the least missing data was selected. In accessions containing plants with varying degrees of genetic relatedness, a single representative was retained from the group of closely related individuals, again selecting the individual with the lowest missing data. Plants identified as genetically unrelated to each other within an accession were retained as independent genotypes. Applying these selection criteria to the 467 multi-plant accessions, together with the 86 accessions represented by a single genotyped plant and additional plants identified from genetically unrelated plants, resulted in a final panel of 609 samples for downstream genetic diversity analyses. Throughout this study, ‘*genotype’* refers to each genetically distinct plant retained for analysis, including both original genebank accessions and genetically distinct plants identified within the same original accession through IBD analysis.

### Genetic diversity and population structure based on Bayesian admixture model

STRUCTURE analysis, based on the admixture model, which allows individuals to derive ancestry from more than one genetically distinct population, identified two to four genetic clusters (K = 2, 3, and 4) among the 609 cowpea genotypes, as supported by the ΔK method of Evanno et al. (2005) (Supplementary Figure S4). A membership coefficient (Q-value) threshold of 0.60 was used to assign genotypes to a population or subpopulation, with genotypes having a Q-value below 0.60 considered admixed.

At K = 2, the study panel was clustered into two main genetic clusters. Cluster I was the largest, comprising 385 genotypes (63% of the collection). This cluster contained the majority (79%) of *V. unguiculata* subsp. dekindtiana genotypes, indicating its wild ancestor relationship with a large proportion of cultivated *V. unguiculata* subsp. *unguiculata* genotypes in the cluster. Cluster II comprised 165 genotypes (27% of the collection) and included all *V. unguiculata* var. *spontanea* genotypes, along with cultivated *V. unguiculata* subsp. *unguiculata* genotypes, indicating a close genetic relationship between these groups. The remaining 59 genotypes (10%) exhibited admixed ancestry between the two clusters and included the majority (80%) of *V. unguiculata* subsp. *pubescens* genotypes and could not be assigned unambiguously to a single genetic cluster based on the 0.60 membership coefficient threshold. Geographically, Cluster I contained 75% of the genotypes originating from southern Africa, 36% of those from East Africa, and 57% of those from West Africa, while Cluster II contained 21% of the genotypes originating from East Africa, 37% of those from West Africa, and only 7% of those from southern Africa.

At K = 3, the genetic structure revealed a clearer separation among the wild and cultivated cowpea groups. The wild subspecies *V. unguiculata* subsp. *dekindtiana* and *V. unguiculata* subsp. *pubescens* formed a distinct genetic cluster (Cluster III), separating from the majority of the cultivated genotypes in Cluster I and the admixed group, respectively. Cluster II comprised cultivated cowpea genotypes together with the majority of the wild *V. unguiculata* var. *spontanea* genotypes. About 58 genotypes exhibited admixed ancestry, with membership distributed among Clusters I, II, and III.

At K = 4, the genetic structure was further refined, with Cluster I identified at K = 3 splitting into two distinct subclusters (Clusters I and IV), while Clusters II and III remained distinct (Figure 3). A total of 167 genotypes, including some *V. unguiculata* var. *spontanea*, exhibited admixed ancestry. The geographic distribution of genotypes varied among the genetic groups. Among genotypes with known origins, Clusters I and II contained the largest proportion of West African and Asian genotypes, whereas Cluster III was predominantly represented by East and Southern African genotypes. Cluster IV showed a strong representation of South African genotypes, while the admixed group included genotypes from several geographic regions, particularly West Africa and Asia.

**Figure 3.**
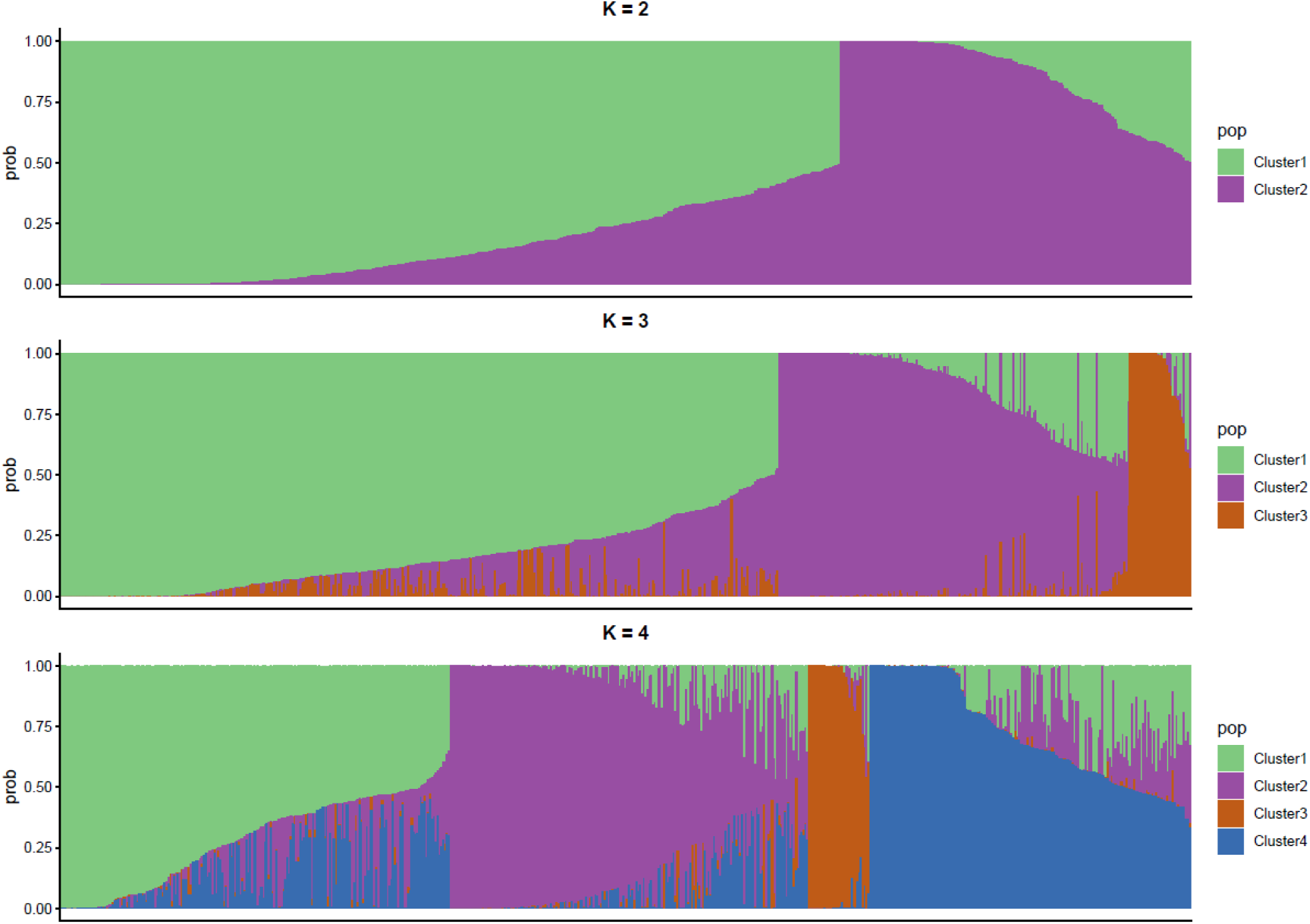
Bar plots showing the inferred genetic ancestry of cowpea genotypes from STRUCTURE analysis at (K = 2) (top), (K = 3) (middle), and (K = 4) (bottom). Each vertical bar represents an individual accession, with different colours indicating the proportional ancestry contributions from the inferred genetic clusters. Genotypes with a single dominant colour represent predominantly assigned ancestry, whereas those displaying multiple colours indicate admixture. Each ancestral cluster is represented by a distinct colour. A minimum ancestry membership threshold of 60% was used to assign genotypes to individual clusters.

### Population structure based on phylogenetic tree and multidimensional scaling

The phylogenetic tree inferred using UPGMA hierarchical clustering was largely consistent with the population structure revealed by the Bayesian admixture analysis in STRUCTURE. The tree revealed two main genetic groups, with Cluster II showing greater genetic relationship with the wild subspecies. These groups were further subdivided into distinct subclusters corresponding to the three wild subspecies (Cluster III) and cultivated *V. unguiculata* subsp. *unguiculata* genotypes assigned to Clusters I, II, and IV in the STRUCTURE analysis (Figure 4A). The three wild subspecies, *V. unguiculata* subsp. *dekindtiana, V. unguiculata* subsp. *pubescens*, and *V. unguiculata* var. *spontanea*, clustered together and formed a distinct genetic group in the UPGMA tree (Figure 4A).

**Figure 4.**
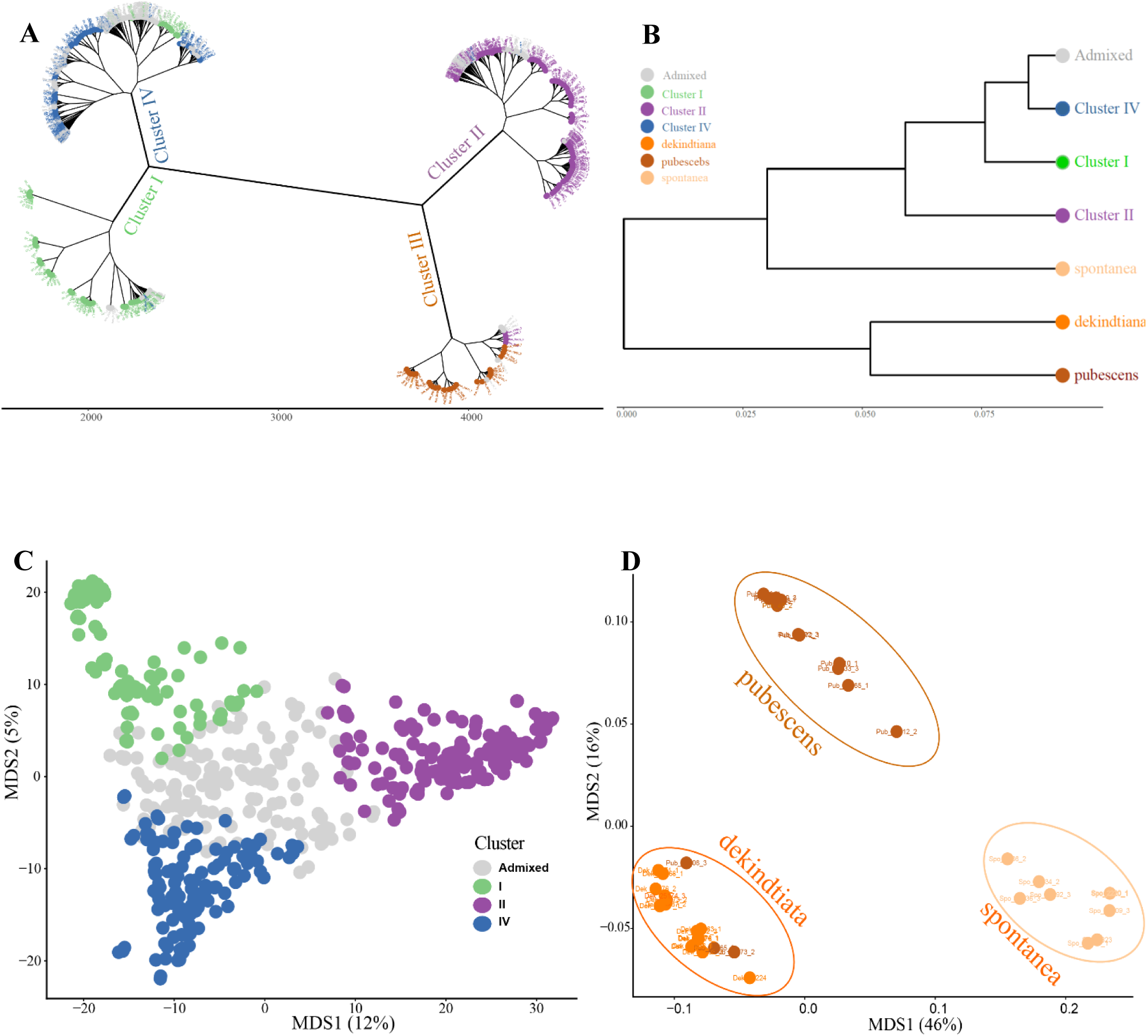
Phylogenetic trees based on UPGMA hierarchical clustering (A and B) and multidimensional scaling (MDS) plots (C and D), illustrating genetic relationships among cultivated and wild cowpea genotypes. (A) UPGMA dendrogram showing the four major genetic clusters identified among individual genotypes. (B) UPGMA dendrogram showing genetic relationships among genotypes grouped according to their STRUCTURE assignments and taxonomic classifications, including the three wild taxa. (C) MDS plot showing the distribution of the three genetic clusters and admixed group within cultivated *V. unguiculata* subsp. *unguiculata*. (D) MDS plot showing the genetic relationships among the three wild taxa. Colours are based on the genetic classifications inferred from STRUCTURE analysis (K = 4).

The genetic relationships among the different groups were further examined by classifying the genotypes according to their respective taxonomic groups and/or STRUCTURE clusters. These comprised the three wild subspecies (*V. unguiculata* subsp. *dekindtiana*, *V. unguiculata* subsp.*pubescens*, and *V.unguiculata* var. *spontanea*), and the three cultivated *V. unguiculata* subsp. *unguiculata* clusters (Clusters I, II, and IV), and the admixed group. The resulting phylogenetic tree showed that Cluster IV and the admixed group were the most closely related, followed by Cluster I, Cluster II, and the wild subspecies *V. unguiculata* var. *spontanea*. The two wild subspecies, *V. unguiculata* subsp. *dekindtiana* and *V. unguiculata* subsp. *pubescens*, formed a distinct clade that was clearly separated from the cultivated groups and *V. unguiculata* var. *spontanea* (Figure 4B).

To further explore the genetic relationships within the collection, separate multidimensional scaling (MDS) was performed for the cultivated *V. unguiculata* subsp. *unguiculata* genotypes and the wild subspecies. The MDS analysis of cultivated *V. unguiculata* subsp. *unguiculata* clearly separated the three genetic clusters, with the admixed group positioned between them. The first two MDS dimensions explained 17% of the total variation (Figure 4C). In contrast, the analysis of the wild taxa revealed clear differentiation among *V. unguiculata* subsp. *dekindtiana*, *V. unguiculata* subsp. *pubescens*, and *V. unguiculata* var. *spontanea*, with the first two dimensions accounting for 62% of the total variation (Figure 4D).

### Population genetic differentiation based on *F*_ST_ and Ne’s genetic distance

The *F*_ST_ values among the cultivated clusters ranged from 0.05 between Cluster VI and the admixed group to 0.30 between Clusters I and II, indicating relatively low to high genetic differentiation among the clusters. Cluster II exhibited very high genetic differentiation from Cluster I (*F*_ST_ = 0.30), high differentiation from Cluster IV (0.23), and moderate differentiation from the admixed group (*F*_ST_ = 0.15). In contrast, Cluster I, Cluster IV, and the admixed group showed low to moderate genetic differentiation from one another. Overall, Cluster II was considerably more genetically differentiated from the other clusters (Table 1).

**Table 1:**
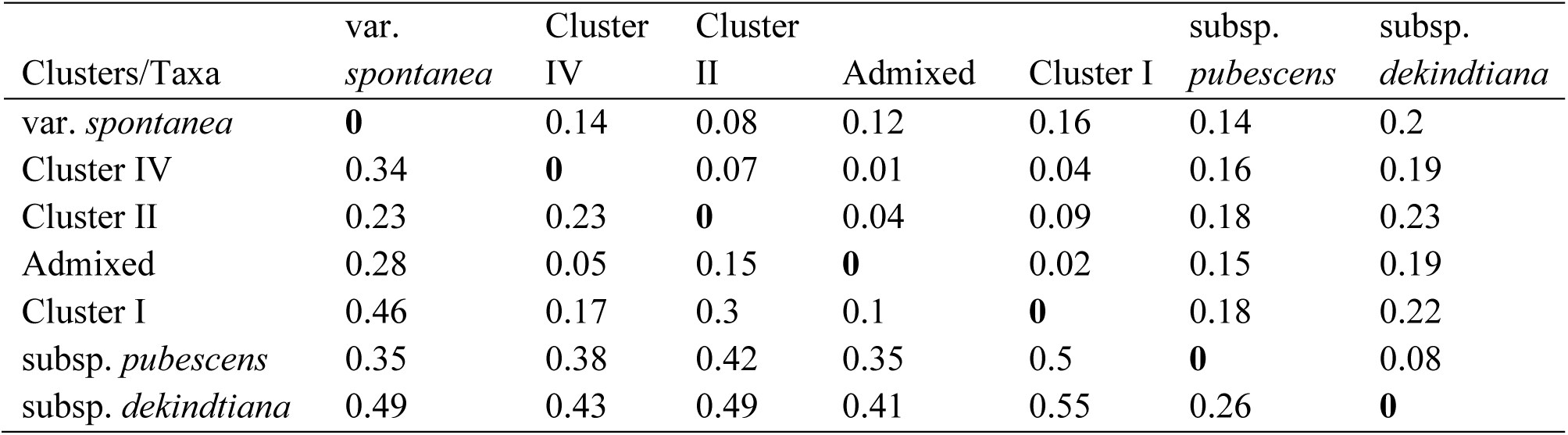
Pairwise *F*_ST_ (below the diagonal) and Nei’s genetic distance (above the diagonal) among the genetic clusters and wild taxonomic groups.

| Clusters/Taxa | var. *spontanea* | Cluster IV | Cluster II | Admixed | Cluster I | subsp. *pubescens* | subsp. *dekindtiana* |
|---|---|---|---|---|---|---|---|
| var. *spontanea* | **0** | 0.14 | 0.08 | 0.12 | 0.16 | 0.14 | 0.2 |
| Cluster IV | 0.34 | **0** | 0.07 | 0.01 | 0.04 | 0.16 | 0.19 |
| Cluster II | 0.23 | 0.23 | **0** | 0.04 | 0.09 | 0.18 | 0.23 |
| Admixed | 0.28 | 0.05 | 0.15 | **0** | 0.02 | 0.15 | 0.19 |
| Cluster I | 0.46 | 0.17 | 0.3 | 0.1 | **0** | 0.18 | 0.22 |
| subsp. *pubescens* | 0.35 | 0.38 | 0.42 | 0.35 | 0.5 | **0** | 0.08 |
| subsp. *dekindtiana* | 0.49 | 0.43 | 0.49 | 0.41 | 0.55 | 0.26 | **0** |

In contrast, the wild taxa showed substantially greater genetic differentiation from the cultivated clusters. The *F*_ST_ values between the three wild taxa and the cultivated clusters ranged from 0.28 to 0.55, with *V. unguiculata* subsp. *dekindtiana* showing the highest differentiation from Cluster I (*F*_ST_ = 0.55) and *V. unguiculata* subsp. *pubescens* showing the second highest differentiation from Cluster I (*F*_ST_ = 0.50) among the other comparisons. The lowest differentiation was between *V. unguiculata* var. *spontanea* and Cluster II. The three wild taxa were also strongly differentiated from one another, with *F*_ST_ values ranging from 0.26 between *V. unguiculata* subsp. *pubescens* and subsp. *dekindtiana* to 0.49 between *V. unguiculata* var. *spontanea* and subsp. *dekindtiana* (Table 1).

Nei’s genetic distance showed a pattern broadly consistent with the *F*_ST_ estimates. Among the cultivated groups, the smallest genetic distance was observed between Cluster IV and the admixed group (0.01), followed by Cluster I and the admixed group (0.02), whereas the greatest distance was observed between Clusters I and II (0.09). The wild taxa generally showed greater genetic distances from the cultivated clusters, ranging from 0.14 to 0.20 for *V. unguiculata* var. *spontanea*, 0.15 to 0.18 for subsp. *pubescens*, and 0.19 to 0.23 for subsp. *dekindtiana*. Among the wild taxa, the smallest Nei’s genetic distance was observed between subsp. *pubescens* and subsp. *dekindtiana* (0.08), whereas the largest was between *V. unguiculata* var. *spontanea* and subsp. *dekindtiana* (0.20). Overall, both *F*_ST_ and Nei’s genetic distance indicated relatively close genetic relationships among the cultivated clusters, while the wild taxa were more strongly differentiated from the cultivated groups and from each other.

### Core collection and subsetting

Before conducting the core collection and subsetting analyses, genotypes belonging to the three wild taxa comprising *V. unguiculata subsp. dekindtiana, V. unguiculata subsp. pubescens,* and *V. unguiculata var. spontanea* were excluded. These genotypes represent a subset of cowpea wild species, are treated separately as an important reservoir of genetic diversity and are considered valuable genetic resources for breeding programs. They are available for distribution upon request through the genebank (https://hdl.handle.net/10568/183794).

The core collection and subsetting analyses therefore focused on the cultivated cowpea genotypes, comprising the three cultivated *V. unguiculata* subsp. *unguiculata* clusters (Clusters I, II, and IV), and the admixed group. A 20% core collection comprising 114 genotypes was developed from the 571-accession cowpea collection to provide a substantially reduced set while retaining broad genetic diversity. The 114 genotypes represented 16 of the 34 countries of origin in the entire collection and included 68 traditional cultivars and three advanced cultivars. The core represented all four genetic groups identified in the collection, comprising 11 genotypes from Cluster I, 35 from Cluster II, 18 from Cluster IV, and 50 from the admixed group (Table 2). Thus, although the number of genotypes and countries of origin was substantially reduced, the major genetic groups present in the entire collection were retained. The genetic diversity statistics indicated that the 20% core retained a high level of diversity. The average entry-to-nearest-entry distance (EN) increased from 0.21 in the entire collection to 0.41 in the core, indicating greater separation among the genotypes retained in the core. The average distance between pairs of genotypes within the core (EE) was 0.46, compared with 0.45 in the entire collection. Expected heterozygosity was also similar between the core (0.23) and the entire collection (0.22), while the Shannon diversity index remained at 8.77 in both datasets. These results indicate that the 20% core captured a substantial proportion of the genetic diversity of the entire collection despite representing only one-fifth of the genotypes. The core therefore provides a relatively small and genetically diverse set that can be distributed worldwide by the genebank upon request.

**Table 2.** Characteristics and representativeness of the 20% and 53% core collections selected from the cultivated cowpea (*V. unguiculata* subsp. *unguiculata*) genotypes maintained in the ILRI forage genebank.

| Parameter | Entire collection | Core Collection (20%) | Core Collection (50%) | Interpretation |
|---|---|---|---|---|
| Number of genotypes | 571 | 114 | 303 | Numbers |
| Number of countries of origin | 32 | 16 | 24 | Geographic div. |
| Number of traditional cultivars | 550 | 68 | 155 | Improvement lev. |
| Number of advanced cultivars | 15 | 3 | 5 | Improvement lev. |
| Cluster IV | 136 | 11 | 54 | Genetic clusters |
| Cluster II | 162 | 35 | 79 | Genetic clusters |
| Cluster I | 110 | 18 | 66 | Genetic clusters |
| Admixed group | 163 | 50 | 104 | Genetic clusters |
| EN | 0.21 | 0.41 | 0.34 | Genetic diversity |
| EE | 0.45 | 0.46 | 0.46 | Genetic diversity |
| (SH | 8,77 | 8.77 | 8.77 | Mean allelic richness |
| He | 0.22 | 0.23 | 0.22 | Mean allelic richness |
| CV | 0.100 | 0.99 | 0.100 | Mean allelic richness |

EN = average entry-to-nearest-entry distance (distance); EE = average distance between pairs of genotypes in the core; SH = Shannon index; He = expected heterozygosity; CV = allele coverage

A larger subset comprising 303 genotypes, representing approximately 53% of the collection (Table 2), was also selected to provide broader genetic representation for molecular characterization and subsequent field evaluation across locations and diverse agro-ecological environments. This subset represented 24 of the 34 countries of origin and included 155 traditional cultivars and five advanced cultivars. All four genetic groups were represented, with 54 genotypes from Cluster I, 79 from Cluster II, 66 from Cluster IV, and 104 from the admixed group. This subset showed an EN value of 0.34, higher than that of the entire collection (0.21), while its EE value (0.46) was similar to that of the entire collection (0.45). Expected heterozygosity was 0.22, essentially identical to that of the entire collection, and the Shannon diversity index remained at 8.77 (Table 2). These results indicate that the 303-accession subset retained broad genetic and geographic representation while reducing the number of genotypes requiring evaluation by almost half. Given its broader representation and closer genetic correspondence to the entire collection, this larger subset provides a practical set for subsequent genomic studies and field evaluation across contrasting agro-ecological environments, where adequate representation of genetic and geographic diversity is important.

## Discussion

This study examined the genetic diversity and population structure of a cowpea (*Vigna unguiculata*) collection conserved in the ILRI forage genebank and demonstrated substantial genetic diversity and population structure within the collection. The collection encompasses genotypes originating from a wide range of geographic regions and comprises both cultivated *V. unguiculata* subsp. *unguiculata* (93%) and wild taxa (7%), including *V. unguiculata* subsp. *dekindtiana*, *V. unguiculata* subsp. *pubescens*, and *V. unguiculata* var. *spontanea*. Together, these genotypes represent a valuable genetic resource for exploring cowpea diversity beyond its conventional use as a grain legume, particularly its potential as a forage crop for livestock production systems.

We generated a large number of co-dominant SNP and dominant SilicoDArT markers, of which approximately 93% of the SNP markers and 83% of the SilicoDArT markers were able to be mapped to the eleven chromosomes of the *V. unguiculata* v1.0 reference genome (Lonardi et al., 2019), indicating good genome-wide representation of the marker dataset. Importantly, marker coverage and distribution were also adequate across the wild taxa, allowing the identification and filtering of high-quality polymorphic markers across both cultivated and wild genetic groups. This relatively high marker recovery across the wild taxa is particularly valuable for characterizing genetic relationships within the broader *V. unguiculata* gene pool. The suitability of a similar GBS approach was demonstrated by Zuluaga et al. (2021), who successfully used GBS to investigate genetic relationships among cowpea cultivar groups, *V. unguiculata* subspecies, and other *Vigna* species. However, it contrasts with our previous observations in the forage grass *Urochloa*, where wild relatives often yielded lower-quality SNP datasets, potentially reflecting their greater genetic divergence from the cultivated species (Muktar et al., 2025). The broad genome coverage and representation of both cultivated and wild taxa therefore provide a robust molecular foundation for assessing population structure, genetic differentiation, and the diversity available for future cowpea improvement. These data also support further genetic and genomic analyses, including genome-wide association studies.

### Integrity of plants within genotypes and implications for cowpea conservation and management

The within-accession identity-by-descent (IBD) analysis provided insights into the genetic integrity and composition of individual cowpea genotypes maintained in the ILRI forage genebank. Approximately 68% of the pairwise comparisons indicated genetic integrity among plants within the corresponding genotypes, suggesting a high degree of within-accession genetic uniformity in these cases. This finding indicates that many genotypes may be genetically homogeneous and that a single representative plant could adequately capture their genetic identity for downstream diversity and genomic studies. Such uniformity can facilitate accession management and characterisation while reducing analytical redundancy.

However, a substantial proportion of pairwise comparisons (22%) indicated varying degrees of genetic relatedness, while a smaller proportion (11%) contained genetically unrelated plants. These findings indicate that genetically distinct individuals may occur under the same accession designation. Such within-accession heterogeneity may reflect historical seed collection practices, the conservation of heterogeneous populations, occasional seed admixture during regeneration and handling, or misclassification of genetically distinct materials under a single accession designation. Many tropical forage genotypes maintained in the ILRI forage genebank were collected several decades ago, primarily across Africa, or received from other genebanks and have since been conserved without targeted selection or genetic improvement. Consequently, some genotypes may contain genetically heterogeneous materials (Negawo et al., in press). Another possible explanation is residual heterozygosity and historical recombination. Although cowpea is predominantly self-pollinated, with reported outcrossing rates of approximately 0 - 5% (Gumede et al., 2022; Fatokun and Ng, 2007), residual heterozygosity may persist in some plants and segregate across generations. Furthermore, even the low level of natural cross-pollination, potentially facilitated by insect pollinators, may introduce genetic variation that accumulates over successive seed multiplication and regenerations (Asiwe, 2009). These processes may contribute to the maintenance of within-accession genetic heterogeneity in genebank collections.

These findings underscore the importance of assessing within-accession genetic integrity before diversity analyses and downstream applications. Within-accession heterogeneity can influence estimates of genetic diversity, population structure, and genotype-trait associations, while also providing valuable information for genebank curation and identifying genotypes that may require further characterisation, purification, or regeneration. Such heterogeneity can also represent a useful source of genetic variation for selecting superior pure lines without necessarily requiring new crosses. Genetically distinct individuals maintained under a common accession identity may harbour additional allelic variation that would be overlooked if only a single plant were selected to represent the accession. These genotypes therefore warrant particular attention during regeneration, characterisation, and core collection development. However, IBD analysis alone cannot establish the causes of the observed heterogeneity. Overall, these findings highlight the value of integrating genomic approaches into conventional genebank management to strengthen the conservation, characterisation, and utilisation of forage genetic resources.

### Genetic differentiation in cultivated cowpea reveals opportunities for conservation and improvement

The molecular analyses revealed substantial genetic differentiation within the ILRI cowpea collection and identified distinct genetic groups among the cultivated and wild taxa. The STRUCTURE analysis supported two to four levels of genetic subdivision, which was largely supported by the UPGMA and multidimensional scaling (MDS) clustering. The agreement between these complementary approaches supports the robustness of the inferred genetic structure and indicates that the observed clustering patterns reflect underlying genetic differentiation among genotypes rather than being specific to a single analytical method. The cultivated *V. unguiculata* subsp. *unguiculata* genotypes were distributed mainly among Clusters I, II, and IV, with an additional group of genotypes showing admixed ancestry, whereas the wild taxa formed a distinct genetic group in Cluster III.

This identification of three main clusters of the cultivated taxa is consistent with previous reports on other cowpea collections (Fatokun et al., 2018; Fiscus et al., 2024; Pearson et al., 2026). Consistent with clustering analyses that detected close genetic relationship among the three clusters, the *F*_ST_ values among the clusters were relatively low to high (0.05–0.30), indicating that, despite their subdivision into distinct genetic clusters, some of the clusters retain considerable genetic similarity. The low differentiation, together with the presence of admixed genotypes, suggests that genetic boundaries within cultivated cowpea are not completely discrete. This pattern may reflect the extensive movement and exchange of cowpea germplasm across regions and the history of cultivation and selection within the species. Cluster II, however, exhibited greater genetic differentiation (*F*_ST_ = 0.30) from Clusters I and IV and the admixed group, indicating a greater degree of genetic separation from these groups. Consistent with previous reports (Fatokun et al., 2018; Fiscus et al., 2024), the clustering did not correspond to the individual countries of origin of the genotypes, which is not unexpected given the movement of cowpea germplasm across national boundaries and the potential sharing of genetically related materials among neighbouring countries. It has been reported that the movement of seeds among farmers in the West and Central Africa sub-region is not limited by national boundaries as farmers in neighbouring communities exchange seeds freely with one another and farmer-to-farmer seed movement has been recognised as a means of disseminating seeds of newly improved varieties (Fatokun et al., 2018;. Seo et al., 2020). However, some correspondence between genetic clusters and geographical origin was observed at the broader regional level. Cluster II comprised predominantly genotypes originating from Asia, particularly India, alongside a substantial number of genotypes from West Africa, whereas Clusters IV contained a greater representation of genotypes from Southern Africa. These patterns suggest that broad geographic regions have contributed to the differentiation of cowpea genetic groups, although national boundaries do not necessarily correspond to genetic boundaries. Similar associations between genetic structure and broad geographic regions have been reported in previous studies, including an analysis of 10,617 genotypes from seven international collections (Pearson et al., 2026) and a core collection of 2,021 cowpea genotypes, which differentiated into two major subpopulations: an Eastern and Southern African (ESA) cluster and a West, Central, and North African (WCNA) cluster (Fiscus et al., 2024). Comparable patterns have also been reported in several smaller subsets of globally collected cowpea germplasm (Huynh et al., 2013; Xiong et al., 2016; Muñoz-Amatriaín et al., 2017; Fatokun et al., 2018; Herniter et al., 2020; Muñoz-Amatriaín et al., 2021).

### Genetic differentiation of wild cowpea taxa and their potential for crop improvement

In contrast to the cultivated groups, the wild taxa exhibited substantially greater genetic differentiation, both among themselves and relative to the cultivated clusters. The three wild taxa were strongly differentiated, with pairwise *F*_ST_ values ranging from 0.28 between *V. unguiculata* subsp. *pubescens* and subsp. *dekindtiana* to 0.57 between var. *spontanea* and subsp. *dekindtiana*. This pronounced differentiation highlights the distinct genetic composition of wild cowpea germplasm and its potential value for broadening the genetic diversity available for crop improvement. These taxa may harbour alleles that are rare or absent in cultivated germplasm, making their conservation and systematic characterization important for the long-term sustainability of cowpea breeding. Their utilization could help broaden the crop’s genetic base and introduce useful traits for improving adaptation to diseases, drought, high temperatures, salinity and nutrient-poor soils (Meyer et al., 2026). For example, *V. unguiculata* subsp. *dekindtiana* has been identified as a potential source of resistance to anthracnose caused by *Colletotrichum cliviicola* and *C. truncatum* (Dada et al., 2026). Some genotypes of *V. unguiculata* subsp. *dekindtiana* exhibit hairiness on stems, leaves, and pods, which may represent a useful morphological trait for improving insect resistance in cultivated cowpea (Ogunkanmi et al., 2019). The wild *V. unguiculata* subsp. *pubescens* may contribute to improved agronomic performance and adaptation to abiotic stresses, and has been associated with resistance to insect pests, including pod borers (Ogunkanmi et al., 2019). Beyond resistance and adaptation traits, wild cowpea germplasm may also harbour valuable nutritional diversity, including variation in grain protein content, dietary fibre, and essential micronutrients (Muranaka et al., 2015). This potential warrants further investigation to identify genotypes with desirable nutritional profiles for future cowpea improvement. Collectively, the strong genetic differentiation observed among the wild taxa supports their conservation as distinct components of the *V. unguiculata* gene pool and highlights their potential as sources of novel alleles for broadening the genetic base of cultivated cowpea. However, the identification and effective utilization of these traits will require targeted phenotypic evaluation and genotyping for further validation of the underlying genetic variation.

The three wild taxa also exhibited substantial genetic differentiation from the three genetic clusters of cultivated cowpea, with pairwise *F*_ST_ values ranging from 0.23 to 0.55. The greatest differentiation was observed between subsp. *dekindtiana* and Cluster I, whereas the lowest differentiation occurred between var. *spontanea* and Cluster II. The relatively closer genetic relationship between var. *spontanea* and Cluster II is consistent with the recognized status of *V. unguiculata* var. *spontanea* as the wild progenitor of cultivated cowpea. This wild annual form occurs naturally across sub-Saharan Africa, often in close proximity to cultivated fields, and represents an important potential source of genetic variation for cowpea improvement (Kebede and Bekeko, 2020).

### Core collections as a strategy for efficient conservation, distribution and characterization

The development of representative core collections is an important strategy for enhancing the conservation, management, and utilization of plant genetic resources. By reducing the number of genotypes while retaining a substantial proportion of the genetic diversity present in the original collection, core collections facilitate more efficient germplasm distribution, characterization, evaluation, and utilization in crop improvement programmes (Mahalakshmi et al., 2007; Fatokun et al., 2018; Fiscus et al., 2024; Wu et al., 2024). However, the effectiveness of a core collection depends on the extent to which it captures the genetic diversity and structure of the original germplasm.

In the present study, the differentiation observed among cultivated genetic clusters, together with the distinct genetic composition of the wild taxa and the admixed group, highlights the importance of considering genetic structure when developing representative subsets of cowpea germplasm. Stratification based on genetic clusters, geographic origin, and taxonomic groups can help ensure that core collections adequately represent the major components of the broader cowpea gene pool. Accordingly, we developed 20% and 53% core collections exclusively from cultivated cowpea (*V. unguiculata* subsp. unguiculata), with the aim of capturing the genetic and geographic diversity within the cultivated gene pool. The resulting subsets serve complementary purposes. The 20% core collection, comprising 114 genotypes, provides a relatively small and manageable set for distribution to researchers and other germplasm users worldwide. In contrast, the larger 53% core collection, comprising approximately 300 genotypes, provides a broader representation of cultivated diversity for more extensive agronomic evaluation, nutritional characterization, genomic studies, and breeding applications. These genotypes could support the identification of superior forage types, selection of genetically diverse parents for crossing, and discovery of favourable alleles associated with forage-related traits. Furthermore, the availability of representative, genome-characterized subsets could facilitate the application of marker-assisted selection and genomic prediction to accelerate the identification and deployment of improved cowpea germplasm (Fiscus et al., 2024; Wu et al., 2024).

The wild taxa, comprising *V. unguiculata* subsp. *dekindtiana*, *V. unguiculata* subsp. *pubescens*, and V*. unguiculata* var. *spontanea*, were considered separately rather than incorporated into the cultivated core collections. This distinction recognizes their complementary value as genetic resources for pre-breeding and research. Maintaining these genotypes as a separate subset would facilitate access by breeders and researchers interested in exploring genetic diversity and potentially useful traits from wild relatives (Meyer et al., 2026; Dada et al., 2026; Ogunkanmi et al., 2019; Muranaka et al., 2015).

Overall, these core collections provide practical resources for enhancing the utilization of the ILRI forage genebank collection and supporting the development of productive, nutritious, and climate-resilient cowpea cultivars for livestock systems. Nevertheless, core collections should complement, rather than replace, the conservation of the entire germplasm collection. Reducing the number of genotypes inevitably carries some risk of losing rare alleles, unique genotypes, and potentially valuable traits that may not be adequately represented in the selected subsets. Continued conservation of the full collection, including wild taxa, together with periodic reassessment of core representativeness as new genetic and phenotypic information becomes available, will therefore remain essential for safeguarding the long-term potential of cowpea genetic resources.

### Summary and conclusions

Overall, this study demonstrates that the ILRI cowpea collection harbours substantial and structured genetic diversity, encompassing both cultivated and wild germplasm. The clear genetic differentiation of the wild taxa, the subdivision of cultivated genotypes into distinct genetic groups, and the presence of admixed genotypes highlight the complexity of the collection and its value as a resource for cowpea improvement. The study also revealed additional genetic diversity among plants maintained under the same accession number, demonstrating the potential to identify genetically distinct materials within the existing genebank collection and to further expand the diversity available for utilization.

The integration of genome-wide molecular markers with passport and geographic information provides a valuable basis for identifying representative and genetically diverse subsets of the cultivated collection for conservation, characterization, and breeding. Such subsets can facilitate targeted field evaluation and the identification of genotypes with desirable traits, while supporting the efficient distribution of germplasm by the ILRI forage genebank to interested researchers and breeders worldwide. The wild taxa, characterized separately from the cultivated core collections, also represent a complementary genetic resource for pre-breeding and further exploration of potentially useful traits. However, the substantial proportion of genotypes lacking geographic origin and other passport information highlights an important gap in the collection’s documentation. Improving the completeness and accuracy of passport data should therefore be a priority for the ILRI forage genebank to enhance the characterization, management, and utilization of its cowpea genetic resources.

Furthermore, the availability of genome-wide molecular markers creates opportunities to complement conventional breeding approaches with marker-assisted selection (MAS), genomic prediction (GP), genomic selection (GS) and emerging artificial intelligence and machine-learning methods. Integrating these genomic approaches with systematic phenotypic evaluation could accelerate the identification and deployment of cowpea germplasm with desirable forage characteristics, including high biomass productivity, improved nutritional quality, adaptation to diverse environments, and favourable methane-related traits. Collectively, these resources and approaches provide a foundation for advancing cowpea forage improvement and supporting more productive, sustainable, and climate-smart livestock production systems.

## Materials and methods

### Plant materials

A total of 1,663 plant samples representing 555 cowpea accessions were included in this study. Multiple plants were sampled from individual accessions to characterize within-accession genetic variation and assess accession genetic integrity. The collection comprised cultivated cowpea (*Vigna unguiculata* subsp. unguiculata) and three wild taxa: *V. unguiculata* subsp. *dekindtiana*, *V. unguiculata* subsp. *pubescens*, and *V. unguiculata* subsp. *unguiculata* var. *spontanea*. Passport data, including accession codes, taxonomic classifications, and geographic origins, were obtained from the ILRI genebank records (Supplementary File S1).

About 10 to 20 seeds per accession were obtained from the ILRI forage genebank and pre-germinated in petri dishes lined with filter paper. Germinated seeds were transplanted into soil-filled pots and maintained in a screenhouse until seedlings developed three to four leaves. Leaf tissue was then collected from multiple individual seedlings per accession for DNA extraction and to assess within-accession genetic variation and genetic integrity.

### DNA extraction and genotyping

Young leaf tissue from each plant was collected in a 2-ml Eppendorf tube, immediately placed in an icebox containing ice, and subsequently stored at -80 °C. The samples were freeze-dried for approximately 48 hours and ground into a fine powder using a tissue lyser (Cat. No./ID: 85300). Genomic DNA was extracted from the powdered leaf tissue using the DNeasy® Plant Mini Kit (Qiagen Inc., Valencia, CA), following the manufacturer’s instructions. DNA concentration and quality were assessed using a NanoDrop spectrophotometer (DeNovix DS-11 FX) and 0.8% agarose gel electrophoresis. DNA concentrations were then adjusted to 50 - 100 ng/μl in 96-well semi-skirted plates.

Genotyping was performed at SEQART-AFRICA (https://www.seqart.net/), Nairobi, Kenya, using the genotyping-by-sequencing (GBS) approach implemented in the DArTseq platform (https://www.Diversityarrays.com/services/dartseq/) (Kilian et al., 2012; Muktar et al., 2019). Sequence reads were aligned to the cowpea reference genome IT97K-499-35 v1.2 (Lonardi et al., 2019) to identify SNP and SilicoDArT markers. Marker filtering was performed using the R packages dartR (Gruber et al., 2018) and SNPRelate (Zheng et al., 2012) in R statistical software (R Core Team, 2026).

### Genetic integrity of plants within accessions

Pairwise identity-by-descent (IBD) analysis was performed using a maximum-likelihood estimation (MLE) approach (Milligan, 2003), based on genome-wide SNP markers, as implemented in the R package SNPRelate (Zheng et al., 2012). For each pair of plants, the estimated IBD coefficients *K*_0_, *K*_1_, and *K*_2_, represented the probability that the pair shared zero, one, or two alleles identical by descent at a randomly selected locus, respectively. These coefficients were used to characterize within-accession genetic uniformity and relatedness among plants.

To classify pairwise genetic relationships, the estimated IBD coefficients were compared with the theoretical expectations for five relationship categories: genetically identical individuals, parent-offspring, full siblings, half siblings, and unrelated individuals. The expected (*K*_0_, *K*_1_, and *K*_2_) values were (0, 0, 1) for genetically identical individuals, (0, 1, 0) for parent-offspring, (0.25, 0.50, 0.25) for full siblings, (0.50, 0.50, 0) for half siblings, and (1, 0, 0) for unrelated individuals.

Each pair was assigned to the relationship category where theoretical IBD coefficients were closest to the estimated values, based on the minimum Euclidean distance in the three-dimensional *K*_0_-*K*_1_-*K*_2_ space (https://bhanzu.com/math/formula/euclidean-distance-formula). Specifically, the distance between the estimated coefficients and the theoretical values for each relationship category was calculated as:

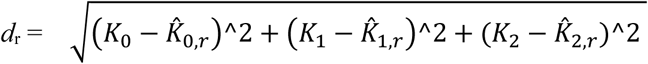

where *K*_0_, *K*_1_, and *K*_2_ denote the estimated IBD coefficients for a plant pair, and *K̂*_0,*r*_, *K̂*_1,*r*_, *K̂*_2,*r*_ represent the theoretical coefficients for relationship category r. Each pair was assigned to the category with the smallest distance. The resulting classifications were used to summarize genetic uniformity and heterogeneity within accessions and to support the selection of representative plants for downstream genetic diversity analyses.

### Genetic diversity and population structure analysis

Genetic population structure was investigated using the Bayesian clustering approach implemented in STRUCTURE (Pritchard et al., 2000), based on filtered, highly polymorphic genome-wide SNP markers. The admixture model was applied, allowing individual genotypes to have ancestry contributions from more than one genetic cluster. The number of genetic clusters (K) was evaluated from 2 to 20. For each value of K, five independent runs were performed using the admixture model with correlated allele frequencies. Each run consisted of a burn-in period of 100,000 iterations, followed by 100,000 Markov chain Monte Carlo (MCMC) iterations. The most likely number of genetic clusters was assessed using the change in log probability of the data and the Delta K methods, both calculated in R statistical software (R Core Team, 2026). Results from independent runs were compared to assess the consistency of inferred population structures. Individual accessions were assigned to genetic clusters based on their estimated ancestry proportions Q. Accessions with an estimated ancestry proportion of at least 60% in a given cluster were assigned to that cluster, whereas accessions that did not meet this threshold for any single cluster were classified as admixed. The resulting cluster assignments were examined in relation to the taxonomic classification and geographic origins of the accessions to characterize patterns of genetic relationships and differentiation among cultivated cowpea and its wild taxa.

### Genetic clustering using hierarchical clustering and multidimensional scaling (MDS)

Genetic distances among genotypes were calculated using Nei’s genetic distance (Nei, 1972) based on genome-wide SNP markers. Hierarchical clustering was then performed using the unweighted pair-group method with arithmetic mean (UPGMA) on the resulting genetic distance matrix, as implemented in the R packages poppr (Kamvar et al., 2014) and adegenet (Jombart, 2008). The resulting dendrogram was used to visualize genetic relationships among genotypes and identify groups of genetically related individuals. Multidimensional scaling (MDS) was also performed based on the SNP genotype data. The first two MDS dimensions (MDS1 and MDS2) were used to visualize the distribution of genotypes and assess patterns of genetic differentiation among the inferred genetic clusters and taxonomic groups.

### Core collection development

Core collections were developed using the filtered polymorphic SNP dataset, together with passport information on geographic origin and genetic cluster assignment, to select representative subsets of the original germplasm collection. Selection was performed using the optimization-based Core Hunter 3 package (De Beukelaer et al., 2018) in R (version 3.2.3), which facilitates the identification of genetically diverse subsets while minimizing redundancy. The average entry-to-nearest-entry distance (EN), allele coverage (CV), Shannon’s allelic diversity index (SH), and expected heterozygosity (EH) were used as the primary optimization objective to maximize genetic dissimilarity among selected genotypes and reduce redundancy within the core. The final subset was compared with the original collection representativeness of the genetic diversity, genetic clusters, and geographic origins.

## SUPPLEMENTARY INFORMATION

Supplementary information consists of Supplemental File S1. Passport data of cowpea accessions, including accession codes, taxonomic classification, and geographic origin; Supplemental File S2. Within-accession pairwise identity-by-descent (IBD) coefficients, assessment of genetic integrity, and classification of individual plants within accessions; Supplemental Figure S1. Photographs of the whole plant and seeds of accession 531, which is conserved in the cowpea germplasm collection but was found to belong to a species other than Vigna unguiculata; Supplemental Figure S2. Distribution of polymorphic information content (PIC), expected heterozygosity (He), and call rate among the polymorphic markers used for genetic diversity analysis; Supplemental Figure S3. Scatter plot illustrating the distribution of pairwise genetic relationships across the defined genetic relationship groups. Supplementary Figure S4. Evanno method plots showing the optimal number of genetic clusters (K) in the cowpea collection.

## ACKNOWLEDGEMENTS

The authors gratefully acknowledge the ILRI Forage Genebank for providing the cowpea germplasm used in this study.

## AUTHOR CONTRIBUTIONS

C.S.J. and M.S.M. conceived, designed, and supervised the project and the manuscript writing; M.S.M. analyzed the data and drafted the manuscript; A.T.N. supported seed acquisition and seedling establishment.

Y.A. raised the seedlings, collected leaf samples, and extracted DNA. All authors contributed to the development of the manuscript, reviewed and approved the final version for publication.

## References

Asiwe, J. A. N. (2009). Insect mediated outcrossing and geneflow in cowpea (Vigna unguiculata (L.) Walp): Implication for seed production and provision of containment structures for genetically transformed cowpea. African Journal of Biotechnology 8, 226–230. Available at: http://www.academicjournals.org/AJB

Boukar, O., Fatokun, C. A., Huynh, B. L., Roberts, P. A., and Close, T. J. (2016). Genomic tools in cowpea breeding programs: Status and perspectives. Frontiers in Plant Science 7. doi: 10.3389/fpls.2016.00757

Boukar, O., Togola, A., Chamarthi, S., Belko, N., Ishikawa, H., Suzuki, K., et al. (2019). “Cowpea [Vigna unguiculata (L.) Walp.] Breeding,” in Advances in Plant Breeding Strategies: Legumes: Volume 7, (Springer International Publishing), 201–243. doi:10.1007/978-3-030-23400-3_6

Cook, B.G., Pengelly, B.C., Schultze-Kraft, R., Taylor, M, Burkart S., Cardoso Arango, J.A., et al. (2020). Tropical forages: An interactive selection tool. 2nd and revised edition. International Center for Tropical Agriculture (CIAT), Cali, Colombia and International Livestock Research Institute (ILRI), Nairobi, Kenya. www.tropicalforages.info.

Dada, A. O., Dania, V. O., Oyatomi, O. A., Abberton, M. T., and Ortega-Beltran, A. (2026). Cowpea (Vigna unguiculata) Landraces and Wild Relatives as Sources of Anthracnose Resistance: Implications for Breeding. Agronomy 16. doi: 10.3390/agronomy16121170

de Meyer, E., van Cauter, F., Vandelook, F., and de la Peña, E. (2026). Comparison of multi-stress resilience in wild and domesticated Cowpea. Scientific Reports 16. doi: 10.1038/s41598-026-35860-4

Dramé, D., Bodian, A., Nguepjop, J. R., Tossim, H. A., Sambakhe, D., Seye, M., et al. (2026). Genetic architecture of cowpea domestication: QTL mapping and comparison shed new light on the dual domestication events. G3: Genes, Genomes, Genetics 16. doi: 10.1093/g3journal/jkaf248

Fatokun, C., Girma, G., Abberton, M., Gedil, M., Unachukwu, N., Oyatomi, O., et al. (2018). Genetic diversity and population structure of a mini-core subset from the world cowpea (Vigna unguiculata (L.) Walp.) germplasm collection. Scientific Reports 8. doi: 10.1038/s41598-018-34555-9

Fiscus, C. J., Herniter, I. A., Tchamba, M., Paliwal, R., Muñoz-Amatriaín, M., Roberts, P. A., et al. (2024). The pattern of genetic variability in a core collection of 2,021 cowpea accessions. G3: Genes, Genomes, Genetics 14. doi: 10.1093/g3journal/jkae071

Franco, A. A. N., Okumura, R. S., Arantes, L. P., Cogo, F. D., Pimenta, S., Mariano, D. de C., et al. (2025). Agronomic Performance of Cowpea Cultivars During the Second Cropping Season in Southwest Minas Gerais, Brazil. Agriculture (Switzerland) 15. doi: 10.3390/agriculture15192055

Herniter, I. A., Muñoz-Amatriaín, M., and Close, T. J. (2020). Genetic, textual, and archeological evidence of the historical global spread of cowpea (Vigna unguiculata [L.] Walp.). Legume Science 2. doi: 10.1002/leg3.57

Heuzé V., Tran G., Nozière P., Bastianelli D., Lebas F., 2015. Cowpea (Vigna unguiculata) forage. Feedipedia, a programme by INRAE, CIRAD, AFZ and FAO. https://www.feedipedia.org/node/233 Last updated on October 20, 2015, 16:20

Huynh, B., Close, T. J., Roberts, P. A., Hu, Z., Wanamaker, S., Lucas, M. R., et al. (2013). Gene Pools and the Genetic Architecture of Domesticated Cowpea. The Plant Genome 6. doi: 10.3835/plantgenome2013.03.0005

Ibié, G. T., Jean, B. T., Inoussa, D., Joseph, T. B. B., Elisabeth, P. Z., Mahamadou, S., et al. (2021). Inheritance and detection of QTL in cowpea resistance to brown blotch disease. Journal of Plant Breeding and Crop Science 13, 123–135. doi: 10.5897/jpbcs2021.0959

IITA. 2026. IITA Cowpea Collection. IITA Accessions 2; [accessed 2026 October 20]. Available from Welcome | IITA Accessions 2

Kodandaraam, M.H., Sabale, P.R., Wangi, N., and Dixit, G.P. (2025). Insect Pests and Diseases of Cowpea: A field guide for diagnosis and management. ICAR-Indian Institute of Pulses Research, Kanpur, PP. 40.

Iseki, K., Olaleye, O., and Ishikawa, H. (2020). Intra-plant variation in seed weight and seed protein content of cowpea. Plant Production Science 23, 103–113. doi: 10.1080/1343943X.2019.1677161

Kebede, E., and Bekeko, Z. (2020). Expounding the production and importance of cowpea (Vigna unguiculata (L.) Walp.) in Ethiopia. Cogent Food and Agriculture 6. doi: 10.1080/23311932.2020.1769805

Kim, D. K., Ochar, K., Iwar, K., Ha, B. K., and Kim, S. H. (2025). Cowpea (Vigna unguiculata L.) production, genetic resources and strategic breeding priorities for sustainable food security: a review. Frontiers in Plant Science 16. doi: 10.3389/fpls.2025.1562142

Kityo, R., Ongom, P. O., Karungi, J., Adjei, E. A., Odoi, J. B., Badji, A., et al. (2025). Genome-wide association study reveals single nucleotide polymorphisms and candidate genes for resistance of cowpea to aphids. African Crop Science Journal 32, 375–391. doi: 10.4314/acsj.v32i4.5

Kongjaimun, A.; Kaga, A.; Tomooka, N.; Somta, P.; Vaughan, D.A.; Srinives, P. The Genetics of Domestication of Yardlong Bean, Vigna unguiculata (L.)Walp. ssp. unguiculata Cv.-Gr. sesquipedalis. Ann. Bot. 2012, 109, 1185–1200. [CrossRef]

Kouam, E. B., Ngompe Deffo, T., Djoufack Tonfack, M. M., Fotso Ngangoua, M. H., Kuete Fokou, R., Djabou Mouafi, A. S., et al. (2026). Cowpea production systems and determinants of adopting improved cultivars by farmers across western highlands and Sudano Sahelian zones of Cameroon. Scientific Reports 16. doi: 10.1038/s41598-026-58214-6

Lazaridi, E., and Bebeli, P. J. (2023). Cowpea Constraints and Breeding in Europe. Plants 12. doi: 10.3390/plants12061339

Liang, Q., Muñoz-Amatriaín, M., Shu, S., Lo, S., Wu, X., Carlson, J. W., et al. (2024). A view of the pan-genome of domesticated Cowpea (Vigna unguiculata [L.] Walp.). Plant Genome 17. doi: 10.1002/tpg2.20319

Lo, S., Muñoz-Amatriaín, M., Boukar, O., Herniter, I., Cisse, N., Guo, Y. N., et al. (2018). Identification of QTL controlling domestication-related traits in cowpea (Vigna unguiculata L. Walp). Scientific Reports 8. doi: 10.1038/s41598-018-24349-4

Mahalakshmi, V., Ng, Q., Lawson, M., and Ortiz, R. (2007). Cowpea [Vigna unguiculata (L.) Walp.] core collection defined by geographical, agronomical and botanical descriptors. Plant Genetic Resources: Characterisation and Utilisation 5, 113–119. doi: 10.1017/S1479262107837166

Lonardi, S., Muñoz-Amatriaín, M., Liang, Q., Shu, S., Wanamaker, S.I., Lo, S., et al. (2019) The genome of cowpea (Vigna unguiculata [L.] Walp.). The Plant Journal, 98, 767–782. Available from: 10.1111/tpj.14349

Mohammed, S. B., Ongom, P. O., Belko, N., Umar, M. L., Muñoz-Amatriaín, M., Huynh, B. L., et al. (2025). Quantitative Trait Loci for Phenology, Yield, and Phosphorus Use Efficiency in Cowpea. Genes 16. doi: 10.3390/genes16010064

Muktar, M. S., Lema, S. D., Negawo, A. T., Assefa, Y., Nigussie, H., Tola, H. M., et al. (2025). Genetic Diversity and Phylogenetic Relationships of Cultivated and Wild Urochloa Species Conserved in the ILRI Forage Genebank. doi: 10.64898/2025.12.20.695694

Mullen, C. NSW Department of Primary Industries and Regional Development. (2026). Summer legume forage crops: Cowpeas, lablab, soybeans. https://www.dpird.nsw.gov.au/agriculture/broadacre-crops/forage-fodder/crops/summer-legume-forage

Muñoz-Amatriaín, M., Lo, S., Herniter, I. A., Boukar, O., Fatokun, C., Carvalho, M., et al. (2021). The UCR Minicore: a resource for cowpea research and breeding. Legume Science 3. doi: 10.1002/leg3.95

Muranaka, S., Shono, M., Myoda, T., Takeuchi, J., Franco, J., Nakazawa, Y., et al. (2016). Genetic diversity of physical, nutritional and functional properties of cowpea grain and relationships among the traits. Plant Genetic Resources: Characterisation and Utilisation 14, 67–76. doi: 10.1017/S147926211500009X

Ofem, N. P., Kamal, N. M., Pearson, S., Shatte, T., Jordan, D., Mace, E., et al. (2025). Genetic diversity and structure of Asian cowpea germplasm. Scientific Reports 15. doi: 10.1038/s41598-025-13511-4

Ogunkanmi, A. L., Ogundipe, O. T., Omoigui, L. O., Odeseye, A. O., and Fatokun, C. A. (2019). Morphological and ssr marker characterization of wild and cultivated cowpeas (vigna unguiculata l. walp). Journal of Agricultural Sciences (Belgrade) 64, 367–380. doi: 10.2298/JAS1904367O

Ogunkanmi, L. A., Ogundipe, O. T., Ng, N. Q., Fatokun, C. A., and Rastilantie, M.- (2005). Genetic diversity in wild relatives of cowpea (Vigna unguiculata) as revealed by simple sequence repeats (SSR) markers WFL Publisher Science and Technology. Available at: www.world-food.net

Omoigui, L. O., Kamara, A. Y., Batieno, J., Iorlamen, T., Kouyate, Z., Yirzagla, J., et al. (n.d.). Transforming African Agriculture Guide to in West Africa Cowpea Production.

Omomowo, O. I., and Babalola, O. O. (2021). Constraints and Prospects of Improving Cowpea Productivity to Ensure Food, Nutritional Security and Environmental Sustainability. Frontiers in Plant Science 12. doi: 10.3389/fpls.2021.751731

Ongom, P. O., Fatokun, C., Togola, A., Garcia-Oliveira, A. L., Ng, E. H., Kilian, A., et al. (2024). A Mid-Density Single-Nucleotide Polymorphism Panel for Molecular Applications in Cowpea (Vigna unguiculata (L.) Walp). International Journal of Genomics 2024. doi: 10.1155/2024/9912987

Osipitan, O. A., Fields, J. S., Lo, S., and Cuvaca, I. (2021). Production Systems and Prospects of Cowpea (Vigna unguiculata (L.) Walp.) in the United States. doi: 10.3390/agronomy

Owade, J. O., Abong’, G., Okoth, M., and Mwang’ombe, A. W. (2020). A review of the contribution of cowpea leaves to food and nutrition security in East Africa. Food Science and Nutrition 8, 36–47. doi: 10.1002/fsn3.1337

Panzeri, D., Nissim, W. G., Labra, M., and Grassi, F. (2022). Revisiting the Domestication Process of African Vigna Species (Fabaceae): Background, Perspectives and Challenges. Plants 11. doi: 10.3390/plants11040532

Paudel, D., Dareus, R., Rosenwald, J., Muñoz-Amatriaín, M., and Rios, E. F. (2021). Genome-Wide Association Study Reveals Candidate Genes for Flowering Time in Cowpea (Vigna unguiculata [L.] Walp.). Frontiers in Genetics 12. doi: 10.3389/fgene.2021.667038

Pearson, S., Hathorn, A., Sun, S., Cruickshank, A., Shatte, T., Munisse, P., et al. (2026). Scaling up orphan crop research: genebank genetics highlight geographic structure in cultivated cowpea from 10 617 global accessions. Plant Journal 125. doi: 10.1111/tpj.70777

Simbauni, J.N., Muraya, M.M., and Isutsa, D.K. (2024). Present characteristics of cowpea variety selection criteria vary significantly in major growing regions of Kenya. International Journal of Biosciences (IJB) 25, 37–49. doi:10.12692/ijb/25.1.37-49

Sansa, O., Abberton, M. T., Ariyo, J., Paliwal, R., Ige, A., Dieng, I., et al. (2024). Genome-wide association studies of photosynthetic and agronomic traits in cowpea collection. G3: Genes, Genomes, Genetics 14. doi: 10.1093/g3journal/jkae233

Sarr, A., Bodian, A., Gbedevi, K. M., Ndir, K. N., Ajewole, O. O., Gueye, B., et al. (2021). Genetic Diversity and Population Structure Analyses of Wild Relatives and Cultivated Cowpea (Vigna unguiculata (L.) Walp.) from Senegal Using Simple Sequence Repeat Markers. Plant Molecular Biology Reporter 39, 112–124. doi: 10.1007/s11105-020-01232-z

Seo, E., Kim, K., Jun, T. H., Choi, J., Kim, S. H., Muñoz-Amatriaín, M., et al. (2020). Population structure and genetic diversity in korean cowpea germplasm based on snp markers. Plants 9, 1–14. doi: 10.3390/plants9091190

Shanko, D., and Andargie, M. (2025). Genetic diversity of root-nodulating Rhizobia associated with cowpea genotypes in different agro-ecological regions: a review. Biologia 80, 2215–2239. doi: 10.1007/s11756-025-02000-8

Sodo, A. M. I., Ongom, P. O., Fatokun, C., Olasanmi, B., Dieng, I., and Boukar, O. (2025). Quantitative Trait Loci Mapping for Yield and Related Traits in Cowpea. Genes 16. doi: 10.3390/genes16030247

Tulu, A., Diribsa, M., and Keba, W. (2023). Forage yield, nutrient composition and in-vitro digestibility of ten early maturing cowpea (Vigna unguiculate) genotypes under diverse locations of Western Ethiopia. Cogent Food and Agriculture 9. doi: 10.1080/23311932.2023.2281087

Veeranagappa, P., Manu, B., Prasad, G., Blair, M. W., Hickok, D., Naveena, N. L., et al. (2022). “Advanced Breeding Strategies for Abiotic Stress Tolerance in Cowpea,” in Genomic Designing for Abiotic Stress Resistant Pulse Crops, (Springer International Publishing), 115–144. doi: 10.1007/978-3-030-91039-6_4

Wu, X., Michael, V. N., López-Hernández, F., Cortés, A. J., Morris, J. B., Wang, M., et al. (2024). Genetic Diversity and Genome-Wide Association in Cowpeas (Vigna unguiculata L. Walp). Agronomy 14. doi: 10.3390/agronomy14050961

Zhang, N., Liu, L., Li, H., Wei, W., Liang, G., Tang, Y., et al. (2024). Effects of Protected Cultivation on Agronomic, Yield, and Quality Traits of Yard-Long Bean (Vigna unguiculata ssp. unguiculata cv.-gr. sesquipedalis). Horticulturae 10. doi: 10.3390/horticulturae10111167

Zolqadri, R., & Li, Y. (2025). A Comprehensive Review of Cowpea Proteins: Chemistry, Extraction, Techno-Functionality, Modification, and Food Applications. Comprehensive Reviews in Food Science and Food Safety 24, 10.1111/1541-4337.70218

Zuluaga, D. L., Lioi, L., Delvento, C., Pavan, S., and Sonnante, G. (2021). Genotyping-by-sequencing in vigna unguiculata landraces and its utility for assessing taxonomic relationships. Plants 10, 1–13. doi: 10.3390/plants10030509.

